# Commensal antigen transfer from keratinocytes to dendritic cells shapes CD8^+^ T cell responses

**DOI:** 10.64898/2026.12.09.772625

**Authors:** Caroline Kim, Claire Cady, William S. Owens, Ruichen Pan, Emilia D. Lim, Jessie J. Y. Liu, Caleb S. Staudinger, Y. Erin Chen

## Abstract

Skin-colonizing *Staphylococcus* (*Staph*) are prevalent human commensals that can unconventionally activate antigen-specific CD8^+^ T cells without infection or myeloid infiltration. Our limited knowledge of the host cells that acquire commensal antigens and initiate this T cell response has stymied therapeutic advancements and prevented a deeper mechanistic understanding of skin immunity. To identify the responsible host cells, we tracked *Staph* through the skin and observed that keratinocytes engulf *Staph* soon after colonization in a strain-specific manner. Keratinocytes then transferred cytoplasmic contents to dendritic cells, which migrated to the skin-draining lymph nodes. These keratinocyte-contacting dendritic cells, but not non-contacting dendritic cells, upregulated classic costimulatory markers and could activate *Staph*-specific CD8^+^ T cells. Our findings reframe the skin barrier as an active immune organizer rather than a passive and mechanical barrier site.

## MAIN TEXT

Commensal bacteria colonize our barrier sites and generate antigen-specific immune responses that are important to host health (*1–5*). How commensal bacteria or their antigens traverse the epithelial barrier to access antigen-presenting cells (APCs), without causing tissue injury and inflammation, is key to understanding and therapeutically manipulating commensal-host crosstalk. However, little is known about this process outside the gut.

Unlike pathogens, which directly invade tissue compartments that are patrolled by professional APCs, commensals reside outside of our bodies and interact primarily with the apical surface of epithelial cells (*6*, *7*). This proximity to epithelial cells and physical separation from APCs raises the question: do epithelial cells mediate commensal-specific immune responses, and if so, how?

A well-studied example comes from the small intestine, where epithelial cells, rather than professional APCs, initiate the antigen-specific CD4^+^ T cell response to segmented filamentous bacteria (SFB), a prevalent gut colonizer in many animal species (*2*). This process requires SFB attachment to intestinal epithelial cells (IEC) followed by active endocytosis of SFB antigens by IECs (*8*, *9*). In other barrier tissues, whether epithelial cells play a similar role to govern commensal-specific immune responses is unknown.

In the skin, colonization by certain strains of *Staphylococcus* (*Staph*) activates antigen-specific CD8^+^ T cells with a remarkable array of functions, including pathogen resistance, wound healing, and tumor clearance (*1*, *10–12*). This CD8^+^ T cell response requires at least two host components: (1) commensal-induced upregulation of endogenous retroviruses in interfollicular keratinocytes leading to cGAS/STING signaling, and (2) migratory conventional type 1 dendritic cells (cDC1s), which likely carry *Staph* antigens from the skin to the skin-draining lymph node, where CD8^+^ T cells are primed (*10*, *13*). However, whether cDC1s, which reside in the dermis, cross the basement membrane to directly capture *Staph* antigens above the epidermis, or whether keratinocytes play a more direct role in antigen capture was previously unknown.

Here, we dissect the path that a commensal *Staph* antigen takes from the outside of the skin to the skin-draining lymph node, where CD8^+^ T cells are first activated. Surprisingly, keratinocytes directly capture skin-colonizing *Staph*, and this occurs in a strain-specific manner. Keratinocytes then transfer cytoplasmic material to downstream dendritic cells (DCs), which upregulate co-stimulatory molecules and migrate to the skin-draining lymph nodes. These DCs with a history of keratinocyte transfer carry *Staph* antigens and are sufficient to recall *Staph*-specific CD8^+^ T cells ex vivo, in contrast to DCs without measurable keratinocyte transfer. This process is largely unaltered by different stages of the hair cycle. Our results establish a paradigm where epithelial cells orchestrate antigen capture and transfer to drive commensal-specific CD8^+^ T cell priming, revealing keratinocytes to be active immune gatekeepers rather than passive barrier cells.

### Development of method to visualize and track commensal capture during in vivo skin colonization

First, we asked whether whole bacteria are required for colonization-induced CD8^+^ T cell activation, or if bacterial products are sufficient. We found that *Staph-*conditioned medium is not sufficient to elicit a robust *Staph*-specific CD8^+^ T cell response (**Fig. S1A**). This led us to hypothesize that direct physical contact between colonizing *Staph* and host cells was required. To identify and characterize these host cells that capture skin-colonizing commensal bacteria, we needed to first develop a highly sensitive approach for three reasons: (1) the skin supports orders of magnitude lower bacterial biomass compared to the gut, (2) commensal bacteria, by definition, do not invade and replicate within host tissues so their presence inside host tissue is at even lower abundance than their colonization burden, and (3) the skin is not an absorptive organ and does not have known transcytotic epithelial cells like M cells in the gut, so we needed to survey across all host cell types and adnexal niches for rare commensal signal. Thus, we employed a dual-labeling strategy to study skin commensals of interest (**Fig. 1A**). First, we labeled the bacterial cytosol by genetically engineering *Staph* to highly and constitutively express the acid-stable fluorescent protein, ZsGreen (*14*, *15*). Second, we labeled the bacterial cell wall by metabolically incorporating 3-azido-D-alanine (ADA), because D-alanine is a prominent feature of bacterial cell walls but not mammalian cells. ADA was then covalently attached to a fluorescent dye, DBCO-AZDye647, using copper-independent click chemistry, which was compatible with continued bacterial viability (**Fig. S1B**) (*16*). Combining these two methods results in *Staph* that are strongly ZsGreen^+^647^+^ double positive (**Fig. 1A-B, S1C**). Our labeling strategy has three main advantages: we can distinguish our *Staph* strains from the pre-existing native mouse microbiota and host components, the simultaneous labeling of multiple bacterial compartments gives us confidence in rare label-positive events within highly autofluorescent skin, and our labeling approach is compatible with both flow cytometry and microscopy. Lastly, bacterial species that are genetically intractable can be labeled using two DBCO dyes, further highlighting the utility of this method for studying commensals.

**Figure 1.**
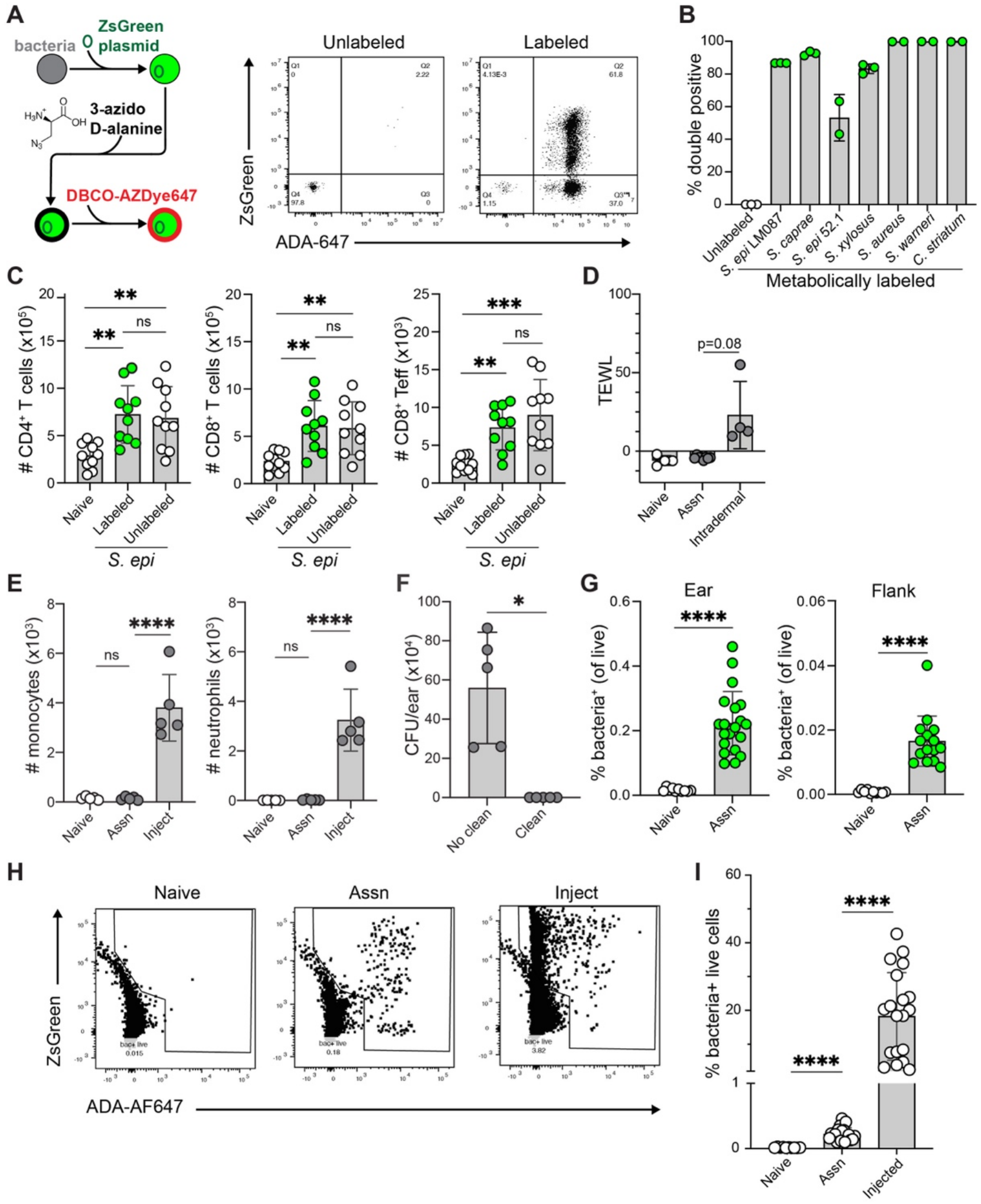
Dual labeling allows for tracking of commensals in skin. **(A)** Left: Schematic of *Staph* labeling strategy. **(B)** Various skin commensals are well-labeled by our approach. Genetically intractable strains such as *S. warneri* are labeled using DBCO-AZDye488 and DBCO-AZDye647. **(C)** Cell counts of CD4^+^ T cells, CD8^+^ T cell and CD8^+^ T effectors (Teff; CD62L^−^CD44^+^) in the ear-draining cervical lymph node 8 days after topical association with wild type or ZsGreen^+^AZDye647^+^ *Staph*. **(D)** Trans-epidermal water loss (TEWL) measurements of mice either topically associated or intradermally injected with *Staph*. **(E)** Monocyte and neutrophil counts in the skin of mice topically associated or intradermally injected with *Staph*. **(F)** Colony-forming units per ear (CFU/ear) at the time of experimental readout before or after cleaning with gentamicin and cytochalasin. **(G)** Frequency of bacteria^+^ cells amongst all live skin cells in naïve or *Staph*-associated mice. **(H)** Representative dot plot of live cells gated for internalized ZsGreen^+^AZDye647^+^ *Staph*. **(I)** Frequency of bacteria^+^ cells in skin of mice topically associated or intradermally injected with ZsGreen^+^AZDye647^+^ *Staph*. Bar graphs display means ± SD. * P < 0.05, ** P < 0.01, *** P < 0.001, **** P < 0.0001, ns = not significant (unpaired *t* test with Welch’s correction was used for two groups or one-way ANOVA followed by Turkey’s HSD post-hoc test correcting for all pairwise comparisons).

Our dual-labeling strategy labels multiple *Staph* species (**Fig. 1B**). Importantly, fluorescent *Staph* colonized mouse skin and elicited T cell responses at similar levels to unlabeled *Staph*, indicating that our labeling method does not disturb normal host-commensal interactions in vivo (**Fig. 1C**).

Since we aimed to observe commensal-host interactions in the non-inflammatory and homeostatic context, we next sought to rule out artifacts from skin abrasions during the bacterial colonization process or from ex vivo engulfment of bacteria during the nearly two-hour skin digestion process. We found no transepidermal water loss (TEWL) (**Fig. 1D**) or infiltration of neutrophils and monocytes (**Fig. 1E**) after colonization; this confirms that our method of swabbing bacteria onto mouse skin does not cause barrier breach or inflammation, in agreement with prior work (*10*). To eliminate ex vivo engulfment of extracellular bacteria, mouse skin was incubated with gentamicin, an antibiotic that targets extracellular bacteria, and cytochalasin, a drug that inhibits any further phagocytosis during the digest (*17*). These additional steps eliminated live bacteria from the skin digest media (**Fig. 1F**). Thus, any ZsGreen^+^647^+^ signal in our downstream flow cytometry analysis of mouse skin could only come from bacteria inside host cells.

Having confirmed our method’s labeling efficiency, specificity, and lack of barrier disruption, we next tested our ability to detect host cells that have engulfed dual-labeled bacteria during in vivo colonization. Topical association of mouse skin with dual-labeled *Staph* resulted in a rare population of host cells positive for our fluorescent markers (hereafter, referred to as bacteria^+^ host cell), making up on average 0.1-0.5% of live cells in the ears and 0.01-0.04% of live cells in the flank (**Fig. 1G**). In contrast to colonization, intradermal injection of dual-labeled *Staph* resulted ∼100-fold more bacteria^+^ host cells and myeloid infiltration (**Fig. 1H-I, Fig. S1D**). Thus, our method can accurately capture rare and specific events of bacterial capture by host cells during physiologic skin colonization.

### Host cellular capture of skin-colonizing bacteria is specific

Having developed a method of labeling commensal bacteria that is compatible with live colonization, preserves commensal-specific T cell responses, and reveals host cellular capture of commensal bacteria across an intact skin barrier, we next wanted to understand the specificity of this capture. Specifically, does capture efficiency depend on the strain identity or is there equal sampling of any material covering the skin, including inert beads?

Previous work showed that different skin commensal bacteria elicit distinct T cell responses, with some strains of *Staph* uniquely able to activate both CD4^+^ and CD8^+^ T cells while others activate only CD4^+^ T cells (*10*, *18*, *19*). In addition to differences in the expression of the CD8^+^ T cell antigen, which we recently defined as PSMε (*18*), we reasoned that distinct commensal-specific immune responses could result from differences in at least two steps. One, if different strains colonize different adnexal niches within the skin or have different adherence factors, they may be engulfed by different host cell populations. And two, it is possible that all colonizing strains are engulfed by the same initial population of host cells, but the downstream signaling within the host cell may differ. To investigate both of these possibilities, we dual-labeled a small panel of skin commensal bacteria and colonized mice with one of the following strains: CD8^+^ T cell-stimulatory strains *S. epidermidis* (*S. epi*) LM087or 52.1, or CD8^+^-non-stimulatory strains *S. aureus*, *S. epi* LM087 Δ*agrCA* (Δ*agr*) (*18*), or *S. warneri*.

Although these different *Staph* strains labeled to a similar extent (**Fig. S1C**), they were captured at distinct frequencies by host cells (**Fig. 2A**). Both the well-described CD8^+^-stimulatory strain *S. epi* LM087 and its non-stimulatory isogenic mutant (Δ*agr*) were captured at high frequencies. This was surprising because Δ*agr* is unable to activate quorum sensing (QS), which is a master regulator of cell envelope and biofilm properties. We also recently showed that QS deletion abolished the colonization-induced T cell response due to loss of antigen expression (*18*). These data now show that QS-regulated features and expression of T cell antigens are nonessential for capture by host cells. In contrast, *S. epi* 52.1, which differs from *S. epi* LM087 by ∼10% of its gene content (Jaccard index = 0.806), was captured at a lower frequency. The even more divergent non-CD8^+^-stimulatory species *S. aureus* and *S. warneri* were also captured at lower frequency (**Fig. 2A**).

**Figure 2.**
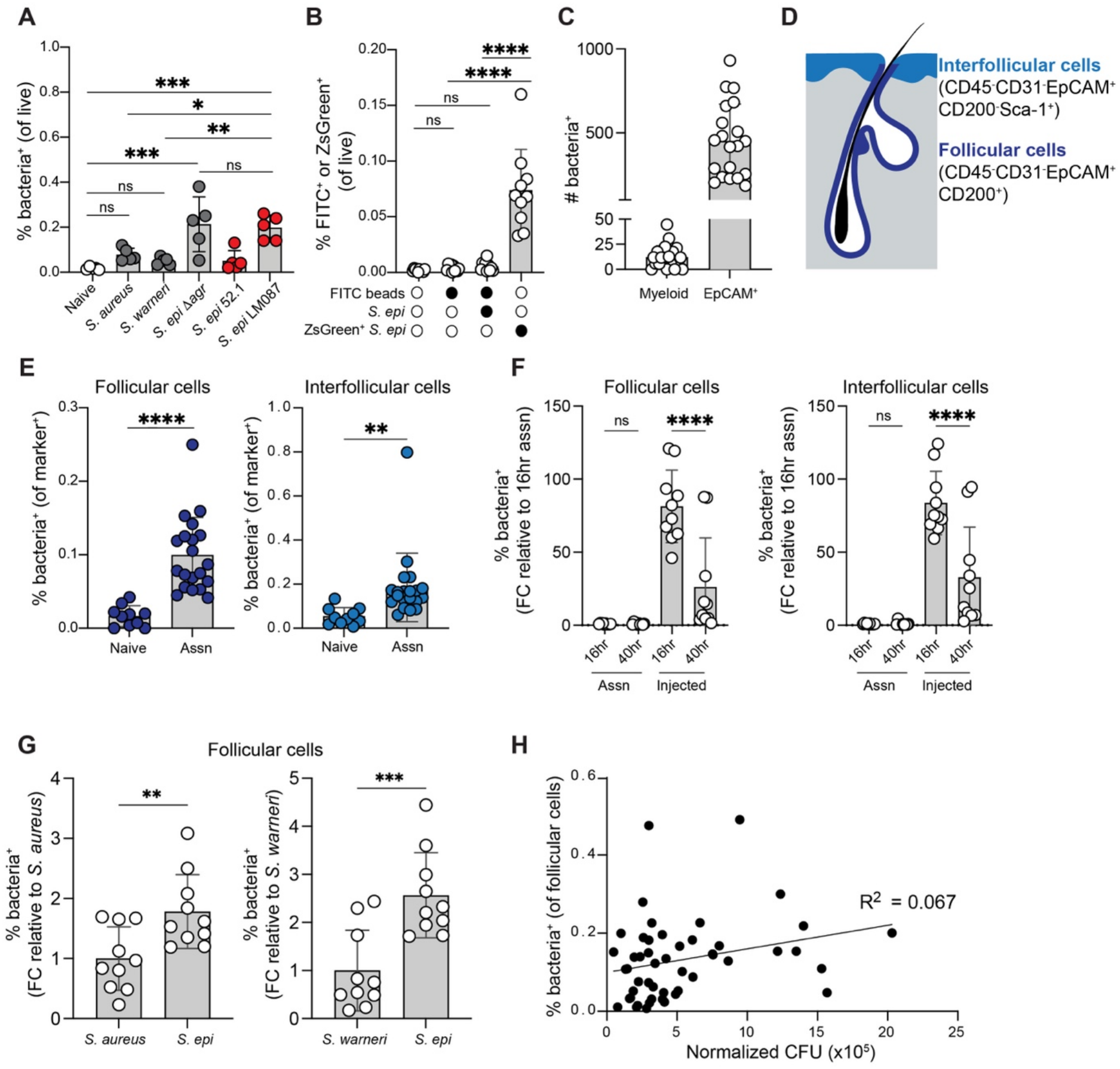
*Staph* uptake by host cells is specific. **(A)** Frequency of bacteria^+^ cells in the skin of mice topically associated with labeled *Staph* species. CD8^+^ T cell-stimulatory strains are shown with red dots. **(B)** Frequency of capture in mice topically associated with FITC^+^ beads (1 μm in diameter), FITC^+^ beads and wild type *S. epi* LM087, or ZsGreen^+^ *S. epi* LM087. **(C)** Normalized counts of bacteria^+^ myeloid vs EpCAM^+^ cells in skin of mice topically associated with ZsGreen^+^ *S. epi*. **(D)** Schematic of hair follicle cross section, showing interfollicular (dark blue) and follicular (blue) keratinocytes with identifying markers used for subsequent flow cytometry. **(E)** Frequency of bacteria^+^ follicular cells and interfollicular cells. **(F)** Time course of bacteria^+^ follicular and interfollicular cells of mice that are either topically associated or intradermally injected with ZsGreen^+^ AZDye647^+^ *S. epi*. Data are shown as fold change relative to the average at 16hr topical association. **(G)** Bacteria^+^ follicular cells of mice topically associated with labeled *Staph* species. Data are shown as fold change of *S. epi* LM087 capture relative to average of *S. aureus* (left) or *S. warneri* (right). **(H)** Frequency of bacteria^+^ follicular cells was not significantly correlated with colonization ability of various *Staph* species (Pearson R^2^ = 0.067, P = 0.07, slope 95% CI −5.376 x 10^-9^ to 1.259 x 10^-7^). Solid line represents a linear fit. Bar graphs display means ± SD. * P < 0.05, ** P < 0.01, *** P < 0.001, **** P < 0.0001, ns = not significant (unpaired *t* test with Welch’s correction was used for two groups or one-way ANOVA followed by Turkey’s HSD post-hoc test correcting for all pairwise comparisons).

We next wondered if host cells specifically engulf bacteria or if they nonspecifically sample molecules applied to the skin. To differentiate between these two possibilities, we used commercially available green-fluorescent (FITC^+^) microspheres with a 1 μm diameter, to mimic the size of most commensal bacteria including *Staph*. Mice were topically associated with either fluorescent microspheres or fluorescent *Staph*, and skin was analyzed 8 hours later by flow cytometry. To account for lack of microsphere replication, we topically applied microspheres every 2 hours. At the time of tissue harvest, despite the skin harboring more microspheres than bacteria (**Fig. S2A-B**), only bacteria were engulfed by host cells, suggesting that process is specific and that abundant materials on the skin surface are not necessarily captured (**Fig. 2B**). While concurrent *Staph* colonization triggered a very modest amount of bead uptake, it was about ∼90% lower than ZsGreen^+^ *Staph* uptake. These data suggest that skin cells recognize features of colonizing *Staph*, perhaps through cell surface receptors, before initiating bacterial uptake; also, bacterial uptake is not associated with additional indiscriminate uptake of neighboring beads.

### Skin commensal bacteria are captured by keratinocytes

We next sought to define the cell population that engulfs skin-colonizing bacteria or bacterial fragments and establish their contribution to the commensal-specific T cell response. To do this, we focused our subsequent experiments on *S. epi* for two reasons. First, the resultant CD8^+^ T cells have a wide range of important functions, including pathogen resistance, wound healing, and tumor control (*10–12*). Second, CD8^+^ T cell activation is typically associated with intracellular pathogens and not extracellular, non-inflammatory, and non-infectious colonists; thus, we hypothesized that the upstream mechanisms underlying this CD8^+^ T cell response were likely to be noncanonical and might elucidate how commensal-immune crosstalk differs from pathogen-immune crosstalk.

Upon skin colonization with *Staph*, we observed a robust population of bacteria^+^ epithelial cells (CD45^−^ EpCAM^+^), at least an order of magnitude more abundant than bacteria^+^ myeloid cells (**Fig. 2C**). This was surprising to us because myeloid cells consist of many professional phagocyte populations, including Langerhans cells, macrophages, and dendritic cells, while skin epithelial cells are primarily thought to be barrier cells. Flow cytometry analysis revealed these bacteria^+^ EpCAM^+^ cells to be a mix of interfollicular (CD45^−^CD31^−^EpCAM^+^CD200^−^Sca-1^+^) and hair follicle keratinocytes (CD45^−^CD31^−^EpCAM^+^CD200^+^), the two primary cell types in the epidermis (**Fig. 2D-E**, **S2C**). Keratinocyte capture of bacteria occurred at a stable frequency from 16 to 40 hours after a single colonization; in contrast, intradermal injection caused an early peak of engulfment that rapidly dropped as the intradermal bacteria were cleared (**Fig. 2F, S2D**). Together with the lack of innate immune infiltration (**Fig. 1E**), these data suggest that keratinocyte capture of bacteria is not the result of accidental skin infection upon topical application. Interestingly, in contrast to interfollicular cells, we found that hair follicle cells are particularly good at engulfing *S. epi* compared to other species such as *S. aureus* and *S. warneri* (**Fig. 2G, S2E-F**). The amount of bacterial capture by hair follicle cells was not significantly correlated with colonization abundance (**Fig. 2H**). This lack of correlation, taken together with the lack of bead capture despite very high abundance on the skin and the variable efficiency of capture across different strains, all suggest that keratinocyte capture of skin-colonizing bacteria is an active process dependent on specific bacterial features.

To confirm bacterial capture by keratinocytes and understand where these events were happening, we next used confocal microscopy to visualize ZsGreen^+^647^+^ *Staph* in situ on mouse skin. Colonizing *Staph* cells were often found in hair follicles, clustering near the follicle opening or on the hair shaft itself (**Fig. 3A**). In contrast to topical association, intradermal injection resulted in a completely different bacterial distribution, where the concentration of bacteria within hair follicles was lost (**Fig. 3B**). Upon higher magnification of colonized skin, ZsGreen^+^647^+^ *Staph* were inside P-cadherin^+^ hair follicle cells, confirming our flow cytometry data (**Fig. 3C, S3A**). At 16 hours, *Staph* colocalized with the early endosome marker EEA1 but not the late endolysosomal marker LAMP1 (**Fig. 3D, S3B**). Between 16 and 48 hours, *Staph* appeared to disperse away from hair follicles and deeper into the dermis, suggesting that they do not enter late endolysosomes within keratinocytes but are instead ferried away from the site of capture (**Fig. 3E-F**). Consistent with this, at 48 hours, bacteria in the dermis co-localized with MHCII+ cells, although these events were rare (**Fig. S3C**). Overall, our results suggest that skin-colonizing bacteria are initially captured by keratinocytes within both interfollicular and follicular niches prior to dispersal deeper within the dermis within 1-2 days of keratinocyte capture.

**Figure 3.**
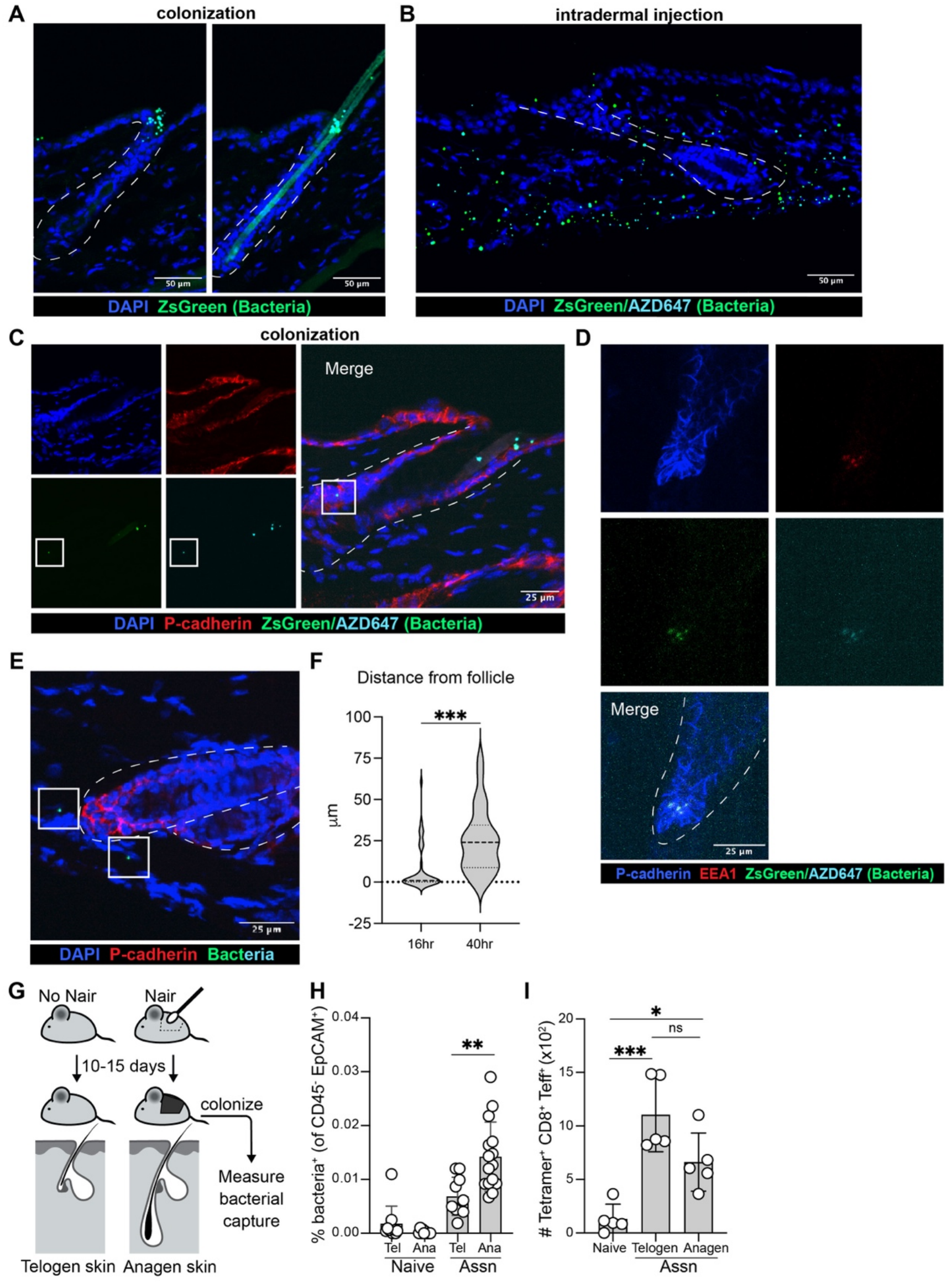
Colonizing *S. epi* colocalize with follicular markers. **(A)** Microscopy of mouse flank skin showing ZsGreen^+^ *S. epi* clustering around an empty hair follicle opening (left) or on the hair shaft itself (right). **(B)** Microscopy of mouse flank skin injected with ZsGreen^+^AZDye647^+^ *S. epi*. **(C)** Representative image of skin topically associated with ZsGreen^+^AZDye647^+^ *S. epi*. Skin was collected for microscopy 16-24 hours post association and stained with DAPI and a follicle marker, P-cadherin. **(D)** At 16-24 hours post association, *S. epi* signal colocalizes with EEA1, a marker for early endosomes, in P-cadherin^+^ cells. **(E)** 48 hours post association, S. epi signal is proximal to, but no longer in follicular cells. **(F)** Distance of *S. epi* signal from nearest P-cadherin^+^ cell. Measurements performed in FIJI. White dashed lines outline hair follicles. **(G)** 6-week-old female C57BL6J mice in telogen were shaved and depilated with Nair to induce hair follicle synchronization. Mice were observed to enter anagen, marked by skin darkening, 10-15 days after depilation. **(H)** Mice in telogen or anagen were topically associated with ZsGreen^+^AZDye647^+^ *S. epi*. Skin was collected 16 hours later to assess the frequency of bacteria^+^ skin cells (CD45^−^EpCAM^+^). **(I)** Mice in telogen or anagen were topically associated with wild type *S. epi* for 3 days before the flank-draining inguinal lymph node was collected. Mice associated in telogen or anagen had similar numbers of CD8^+^ T effs specific for the *S. epi* antigen (tetramer^+^, fMFIINL:H2-M3). Bar graphs display means ± SD. * P < 0.05, ** P < 0.01, *** P < 0.001, **** P < 0.0001, ns = not significant (unpaired *t* test with Welch’s correction was used for two groups or one-way ANOVA followed by Turkey’s HSD post-hoc test correcting for all pairwise comparisons).

We then wondered if the hair cycle, which changes skin anatomy, would influence the ability of keratinocytes to capture skin-colonizing bacteria, and if this would change the downstream T cell response. We first induced hair cycle synchronization using a depilatory cream as previously established (*20–22*), and then assessed keratinocyte capture of dual-labeled bacteria during anagen (growth phase of the hair cycle) versus telogen (resting phase) (**Fig. 3G**). Anagen keratinocytes had only slightly higher frequency of bacterial capture compared to telogen keratinocytes (**Fig. 3H**), and the downstream *Staph*-specific CD8^+^ T cell response was similar between these two hair cycle stages (**Fig. 3I**). These data suggest that keratinocyte capture of skin-colonizing bacteria is a homeostatic feature of the skin that is largely independent of hair cycling.

### *Staph* colonization induces keratinocyte-to-dendritic cell antigen transfer

Consistent with prior work, we confirmed that activation of antigen-specific CD8^+^ T cells during skin colonization by *Staph* requires migratory dermal dendritic cells (DCs), as *Staph*-specific T cell priming in the skin-draining lymph node was abolished in *Ccr7-/-* mice (**Fig. S4A**) (*10*). Based on this and our results that keratinocytes capture colonizing *Staph*, we hypothesized that keratinocytes pass either whole *Staph* or *Staph* antigens to migratory dermal dendritic cells, which then traffic to the skin-draining lymph nodes to prime *Staph*-specific CD8^+^ T cells.

Our approach using dual-labeled *Staph* could identify early events of bacterial capture by host cells but cannot reliably track *Staph* beyond the skin due to loss of the fluorescence signal through bacterial cell death and proteolysis. Therefore, to detect events downstream of bacterial capture by keratinocytes, we used a previously validated mouse model that labels physical contact between keratinocytes and other cells and has previously been used to track keratinocyte-cDC1 interactions (*21*). In this mouse model (*K14-Cre;Rosa-lsl-tdTomato*, hereafter K14-tdTomato), a keratinocyte-specific promoter drives Cre recombinase-mediated excision of a floxed STOP cassette, resulting in tdTomato red fluorescent protein expression only within keratinocytes (**Fig. 4A**). Physical transfer of cytoplasmic contents containing Cre and/or tdTomato mRNA and/or protein from keratinocytes to other cells results in non-keratinocytes becoming tdTomato^+^ (**Fig. 4B**) (*21*, *23*). Using this model, we could therefore infer that any tdTomato^+^ dendritic cells within skin-draining lymph nodes must have acquired keratinocyte cytoplasmic contents within the skin.

**Figure 4.**
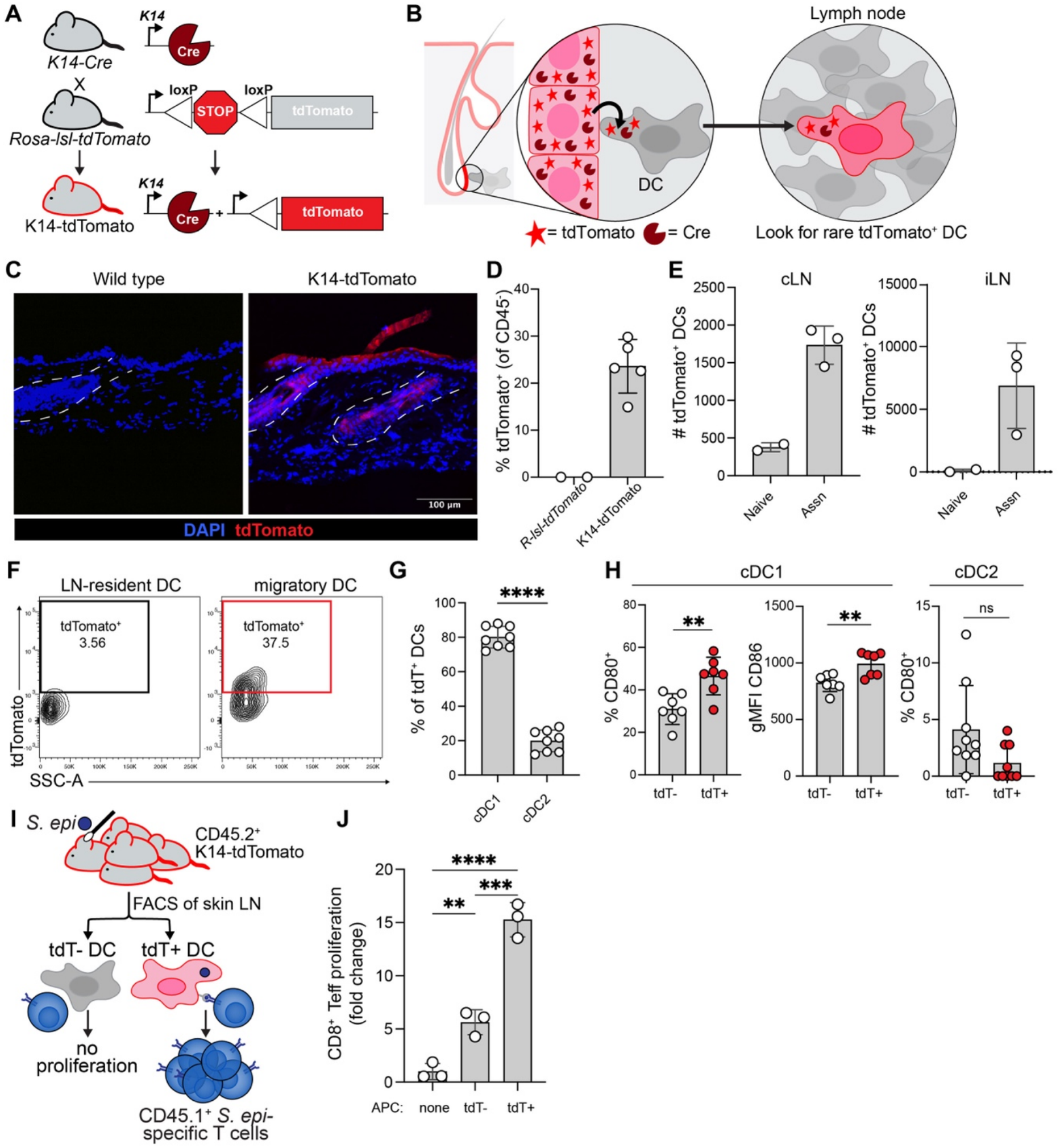
Dendritic cells collect commensal antigens from keratinocytes to prime the CD8^+^ T cell response. **(A)** Keratin14-Cre (K14-Cre) mice crossed with Rosa-lsl-tdTomato produce offspring (K14-tdTomato) that express both Cre and tdTomato in keratinocytes. **(B)** Schematic showing interaction between a tdTomato^+^ keratinocyte and a tdTomato^−^ migratory dendritic cell. Cytoplasmic transfer of tdTomato protein/mRNA or Cre protein/mRNA causes the recipient dendritic cell to become tdTomato^+^. **(C and D)** Compared to wild type or Rosa-lsl-tdTomato mice, K14-tdTomato mice have tdTomato expression in keratinocytes as detected by **(C)** microscopy and **(D)** flow cytometry. White dashed line outlines the hair follicle. **(E)** Skin association of K14-tdTomato mice with *S. epi* induces an accumulation of tdTomato^+^ migratory dendritic cells in the skin-draining lymph nodes. **(F)** Migratory cDC1s in skin-draining lymph nodes of K14-tdTomato mice are more tdTomato^+^ compared to lymph node resident dendritic cells, which have no contact with keratinocytes. **(G)** Frequency of cDC1s vs cDC2s in migratory tdTomato^+^ dendritic cells in the skin-draining lymph nodes. **(H)** CD80 or CD86 expression in tdTomato^+^ vs tdTomato^-^ cDC1s or cDC2s. **(I)** Schematic of the T cell recall assay for **(J)**. tdTomato^+^ or tdTomato^−^ antigen presenting cells (CD3^−^CD19^−^NK1.1^−^MHCII^+^) from *S. epi*-associated K14-tdTomato mice are co-cultured with bead-isolated *S. epi*-specific Teff from CD45.1^+^ mice injected with *S. epi*. Proliferation was measured after 5 days via flow cytometry with counting beads. Bar graphs display means ± SD. * P < 0.05, ** P < 0.01, *** P < 0.001, **** P < 0.0001, ns = not significant (unpaired *t* test with Welch’s correction was used for two groups or one-way ANOVA followed by Turkey’s HSD post-hoc test correcting for all pairwise comparisons).

We first confirmed that tdTomato was detectable in the keratinocytes of K14-tdTomato mice (**Fig. 4C-D**). In naïve mice, the skin-draining lymph nodes contained a very low baseline number of tdTomato^+^ DCs, consistent with previously described homeostatic transfer between keratinocytes and Langerhans cells (*23*). However, colonization induced a ∼3-4-fold increase in the number of tdTomato^+^ DCs (CD45^+^CD64^−^MHCII^high^CD11c^+^) within the skin-draining lymph nodes (LN), suggesting increased contact and transfer of material between keratinocytes and migratory DCs (**Fig. 4E**). This was a remarkable increase given the lack of detectable myeloid infiltration into the skin (**Fig, 1E**), highlighting the sensitivity and specificity of our assay. Notably, these tdTomato^+^ DCs were MHC II-high, consistent with their identity as migratory DCs, in contrast to LN-resident dendritic cells (MHC II-intermediate), which do not have contact with keratinocytes and remain tdTomato^−^ (**Fig. 4F, S4B**). Within tdTomato^+^ migratory DCs, ∼80% were CD103^+^ conventional type 1 DCs (cDC1s, CD103^+^) and ∼20% were cDC2s (CD103^−^CD207^-^ CD11b^+^) (**Fig. 4G, S4B**). While tdTomato^+^ cDC2s did not upregulate co-stimulatory markers, tdTomato^+^ cDC1s had higher surface expression of co-stimulatory molecules CD80 and CD86 compared to tdTomato^−^ cDC1s, suggesting that these cDC1s not only acquired cytoplasmic contents from keratinocytes but also became more activated (**Fig. 4H, S4C**).

Since cDC1s are particularly good at antigen cross-presentation and CD8^+^ T cell activation, we hypothesized that tdTomato^+^ DCs acquired *Staph* antigens from keratinocytes and were the primary population responsible for activating *Staph*-specific CD8^+^ T cells in the lymph node. To test this, we sorted out tdTomato^+^ versus tdTomato^−^ DCs from the skin-draining lymph node of K14-tdTomato mice colonized by *S. epi*. Given the non-inflammatory nature of colonization resulting in very small numbers of tdTomato^+^ DCs in the LN, approximately 10-15 mice were required to isolate 100K-200K tdTomato^+^ DCs for ex vivo T cell recall. We then co-cultured these DCs with a population highly enriched in *Staph*-specific CD8^+^ effector T cells isolated from mice that were intradermally injected with *S. epi* (**Fig. 4I**). We found that while tdTomato^−^ DCs were able to modestly recall and expand Staph-specific CD8^+^ T cells, tdTomato^+^ DCs were significantly better, expanding Staph-specific CD8^+^ T cells nearly three times more (**Fig. 4J**). The ability of tdTomato^+^ DCs to expand *Staph*-specific CD8^+^ T cells, without the addition of any antigens or adjuvants, suggests that cytoplasmic transfer from keratinocytes provided sufficient antigen and potentially other activating signals to allow for CD8^+^ T cell priming. Thus, keratinocyte transfer of commensal antigens to DCs was sufficient to poise DCs for *Staph*-specific CD8^+^ T cell activation.

## DISCUSSION

Coexisting with a dynamic, complex microbiota while balancing tolerance with immune readiness is a fundamental and constant challenge for our barrier sites. This balance requires highly bidirectional crosstalk between epithelial cells and professional immune cells. In the skin, *Staph* colonization induces many immune-activating signals in keratinocytes that help maintain tissue homeostasis. For example, *S. epi* colonization upregulates ERV expression and subsequent cGAS/STING activation, which helps to recruit IL-17A-producing CD8^+^ T cells that accelerate wound healing (*11*, *13*). *Staph* colonization also increases keratinocyte production of cytokines like IL-1β, which promote skin regeneration (*22*, *24*).

Although keratinocytes can influence the behavior of multiple immune populations in the skin, including APCs (*25*), whether they directly help APCs obtain commensal antigens has been unclear. In the gut, IECs directly obtain SFB antigens through endocytosis, although how this antigen is transferred between the IECs and professional APCs remains an area of active investigation (*9*, *26*). An intriguing recent study suggests that IECs may also directly present MHC class I-restricted antigen to CD8^+^ T cells to expand them within the gut and this influences SFB-specific CD8^+^ T cells towards a less inflammatory state (*27*). However, the gut epithelium is a simple columnar epithelium that is only one cell layer thick; whether any epithelial cells in a stratified squamous epithelium like the skin directly participate in uptake of commensal antigens and activation of commensal-specific T cells was unknown.

Here, we identified keratinocytes as critical initiators of the commensal *Staph*-specific CD8^+^ T cell response. Although keratinocytes have been observed to phagocytose apoptosing keratinocytes to maintain epithelial homeostasis, they have not been seen to capture bacteria or foreign materials in vivo, outside of infectious or inflammatory contexts (*20*, *28*). Here, we show that not only do keratinocytes initially capture skin-colonizing bacteria but they also transfer antigenic material to downstream DCs, which then migrate to the LN and upregulate co-stimulatory molecules. These DCs were sufficient to reactivate *Staph*-specific CD8^+^ T cells ex vivo without any added antigens or adjuvants, in contrast to DCs without a history of cytoplasmic transfer from keratinocytes. Thus, keratinocytes participate in active surveillance and capture of microbes that live on the skin. This finding challenges the conventional view that professional antigen-presenting cells are the primary initiators of T cell responses.

This work opens many new future questions. Keratinocytes are known to transfer material to neighboring Langerhans cells, which also reside in the epidermis (*23*, *29*), but how keratinocytes transfer material across the basement membrane to dermal dendritic cells is unknown, especially in the colonization setting where there are no hallmarks of inflammation or barrier breach. Langerhans cells and keratinocytes can transfer cytoplasmic material to each other in vitro through nanotubes, and not through LC phagocytosis of dead cells or of exosomes (*23*). In other in vitro studies, DCs and macrophages can sample living tumor cells through trogocytosis, which biases towards cross-presentation of tumor antigens on MHC class I, compared to phagocytosis of dead cells (*30*). In our study, keratinocyte to DC transfer ultimately leads to cross-presentation of *Staph* antigen to CD8^+^ T cells. Therefore, how bacterial antigens are acquired from the keratinocyte—whether through exosome release, membrane nanotube formation, or direct cell-cell contact—and how this mode of antigen acquisition differs across physiologic contexts and ultimately shapes the downstream T cell response are all important questions for future investigation.

In addition to the mechanism of keratinocyte to DC transfer, the mechanism of bacterial uptake is also an important future question. The specificity of bacterial capture by keratinocytes, demonstrated by the failure of 1-μm microspheres and non-living particles to be engulfed, suggests that keratinocytes recognize specific molecular patterns or structural features unique to commensal bacteria. Capture efficiency is maintained despite deletion of the QS master regulator within one strain but varies across diverse *Staph* strains, indicating that bacterial capture may be governed by strain-specific surface-associated molecular patterns recognized by keratinocyte receptors, which may be expressed broadly across keratinocytes or only within specific subpopulations. Future work identifying the specific receptors and bacterial ligands involved in this interaction could reveal conserved mechanisms for commensal sensing across different epithelia and tissues.

Together with previous studies in the gut, our findings establish epithelial cells in the skin as active immune gatekeepers. These findings reframe our understanding of epithelial cell function from passive barriers to active immune organizers.

## ACKNOWLEDGEMENTS

We are deeply indebted to members of the Chen Lab for helpful suggestions and comments on the manuscript. We thank lab members from the Lamason (MIT), Li (MIT), and Naik (Mount Sinai) labs for their generous microscopy protocol assistance. We thank the Broad Institute animal facility staff. This work was supported by HHMI Hanna H. Gray Fellowship (YEC, CS); NIH grant 1R21CA293614-01A1 (YEC, WO); Searle Scholars Award (YEC, CK); Damon Runyon-Rachleff Innovator Award (YEC, JJYL); Leo Foundation (YEC, CK, CC, EL).

## AUTHOR CONTRIBUTIONS

Conceptualization, methodology, visualization, writing: YEC, CK Supervision, project administration, funding acquisition: YEC Investigation, editing: CK, CC, WO, RP, EL, JJYL, CS

## AUTHOR INFORMATION

Correspondence and requests for materials should be addressed to and will be fulfilled by the Lead Contact, Y. Erin Chen.

## DATA and MATERIALS AVAILABILITY

All analyzed data are presented in this study or the supplementary materials. All materials used in this study are commercially available or available upon request.

## SUPPLEMENTARY MATERIALS

Materials and Methods

Figs. S1 to S4

Tables S1 to S2

