## Supplementary Materials for "Commensal antigen transfer from keratinocytes to dendritic cells shapes CD8^+^ T cell responses"

*Corresponding author. Email: erinchen@yeclab.org


**This PDF file includes:**

- Materials and Methods
- Figures S1-S4
- Tables S1-S2

### METHODS

#### Mice

Wild-type (WT) C57BL/6J, C57BL/6J-CD45a (CD45.1 WT, #002014), K14-Cre (#018964), Ai14 (#007914) and CCR7-/- (#006621) specific pathogen-free (SPF) mice were purchased from Jackson Laboratory. For in vitro T cell priming, OT-I/*Rag2-/-* mice (#2334) were obtained from Taconic Farms and bred in-house. For fate-mapping dendritic cells and in vitro T cell recall, K14-tdTomato mice were generated by crossing K14-Cre with Ai14 (*Rosa26-lsl-tdTomato*). All mice were bred and maintained under pathogen-free conditions at an American Association for the Accreditation of Laboratory Animal Care (AAALAC)-accredited animal facility at the Broad Institute and housed in accordance with the procedures outlined in the Guide for the Care and Use of Laboratory Animals. All experiments were performed under an animal study proposal (0358-01-23-1) approved by the Broad Institute Animal Care and Use Committee. Sex and age-matched mice between 6 and 12 weeks of age were used for each experiment. When possible, preliminary experiments were performed to determine requirements for sample size, taking into account resources available and ethical, reductionist animal use. Exclusion criteria such as inadequate staining or low cell yield due to technical problems were pre-determined. Animals were assigned randomly to experimental groups.

#### Bacterial cultures and topical association

*Staphylococcus* strains were cultured for 18 hours in Brain Heart Infusion broth (BHI) at 37°C shaking (*1*). *S. epi* strain LM087 was obtained from Dr. J. Segre at the NIH (*2*). All strains used in this study are listed in **Table S1**. For topical association of bacteria, each mouse was associated by placing 1 mL of the bacterial suspension, approximately $10^9$ colony-forming units/ml (CFU/ml), across the ear skin surface using a sterile polyester swab. Application of bacterial suspension was repeated up to three times, as indicated in the text. In experiments involving topical application of various bacterial species or strains, cultures were normalized by $OD_{600}$ to achieve similar bacterial density (approximately $10^9$ CFU/mL).

#### Quantification of skin colonization

Quantification was performed as previously described (*3*). Briefly, skin-colonizing bacteria were isolated at the experiment endpoint by bead-beating one ear from each mouse with sterile 5 mm stainless steel beads (Qiagen #69989) in 1 mL PBS for 5 minutes at maximum speed using a TissueLyser (Qiagen). Serial dilutions were then plated onto BHI plates and grown at 37°C for 18-48 hours aerobically until single colonies could be clearly discerned by eye to enumerate colony-forming units (CFU). CFUs are reported as normalized per ear.

#### Click chemistry labeling of *Staphylococcus*

*Staph* were labeled with DBCO-dyes as previously described (*4*). *Staph* were grown overnight in BHI containing 100uM of 3-azido-D-alanine at 37 °C with shaking, so the analog could be fully incorporated into peptidoglycan. Cells were pelleted at 7,000 × g for 3 min and washed three times with 1X PBS (pH 7.4) supplemented with 1% BSA to remove unincorporated analog. Washed cells were resuspended in 1% BSA in 1X PBS with 20 µM dibenzocyclooctyne (DBCO)-conjugated fluorophore for 6 hours at 37 °C with shaking temperature protected from light. No copper catalyst was used to preserve bacterial viability, so the reaction relied on strain-promoted azide–alkyne cycloaddition. Cells were washed five times in PBS supplemented with 1% BSA to remove unreacted dye, then resuspended in BHI and directly topically associated onto mice. Labeling was assessed by flow cytometry using the 660 laser for excitation and a 660/20 bandpass filter for detection of DBCO-AZDye647 incorporation. Fluorescence was compared with the D-alanine and no-DBCO controls.

#### Hair cycle synchronization

6-7-week-old C57BL/6 mice in telogen were anesthetized and shaved on their flanks before a depilatory cream (Nair) was topically applied to their skin for no longer than one minute (*5, 6*). The cream was then thoroughly removed with water-moistened gauze, and the skin was rinsed to remove all residue. This was designated day 0 of the induced hair cycle. At 10-12 days, the skin was observed to blacken, visually confirming entry into anagen (*7*). At this time, mice were topically associated with *Staph* as described above.

#### Trans-epidermal water loss (TEWL)

Mice were anesthetized via isoflurane prior to TEWL measurements. A non-invasive probe (Tewameter, C+K) was used on flank skin. Measurements were taken until the standard deviation for each mouse dropped below 0.5 $g/m^2/h$ (*8*). For consistency, the same individual performed all TEWL measurements.

#### Tissue processing and flow cytometry

Cells from the ear pinnae were isolated as previously described (*9*). Cells from flank skin were isolated as previously described (*7*). For experiments measuring skin cell capture of colonizing bacteria, gentamicin (50ug/mL) and cytochalasin D (5uM) were added to the skin digest media to kill extracellular bacteria and to prevent any additional uptake during the digest period. Skin-draining cervical lymph nodes were dissociated by mechanical disruption over a 100 µm sterile filter (Miltenyi SmartStrainer) to generate single-cell suspensions. All antibodies are listed in **Table S2** and each staining described below was performed in the presence of purified anti-mouse CD16/32 (clone 93) and 0.2 mg/mL purified rat gamma globulin (Jackson Immunoresearch).

Single cell suspensions were incubated with combinations of fluorophore-conjugated antibodies against surface markers (**Table S2**) in PBS with 5% FBS for 25 min at 4°C and then washed. Fixable Viability Dye eFluor™ 780 (Invitrogen Life Technologies) was used to exclude dead cells. Skin cell populations were analyzed following the gating strategy previously described (*31*).

If tetramer staining was used, PE- and APC-labeled fMFIINL:H2-M3 tetramers (NIH Tetramer Core) were stained at a 1:100 dilution in RPMI with 10% FBS for 30 min at RT before proceeding to surface staining described above.

Data acquisition was performed on a Cytoflex LX flow cytometer using CytExpert (Beckman Coulter) or LSR Fortessa flow cytometer using FACSDiVa software (BD Biosciences), and data were analyzed using FlowJo software (BD Life Sciences). Cell sorting was performed on a MA900 Multi-Application Cell Sorter (Sony).

Cell counts were calculated using Precision Count Beads (Biolegend) per the manufacturer’s protocol. Cell counts are reported normalized per pair of ears or pair of lymph nodes.

#### Conditioned media preparation

*Staph* was grown overnight in BHI media at 37°C with shaking. The next morning, *Staph* were pelleted at 3500 rcf and the supernatant was filtered through a 0.45 μm sterile syringe filter (Cytiva 4614). This process was repeated once more to eliminate any viable Staph. 5 μl of the final conditioned media was plated on a BHI agar plate and grown overnight at 37°C to ensure that no colonies grew.

#### Fluorospheres

FITC+ Fluospheres were purchased from Thermo Scientific (F13081). Beads were diluted to match the concentration of *Staph* applied to the skin and washed once in 1X PBS to remove the azide preservative. Once washed, beads were resuspended in BHI media for topical application to mouse skin.

#### CCR7 KO adoptive transfer

This was performed as previously described (*1*). Briefly, OTI cells were harvested from the lymph nodes and spleen of OT-I/Rag2-/- mice and dyed with Cell Trace Violet (Thermo Scientific C34557) according to manufacturer’s instructions. *Ccr7* -/- and WT C57BL/6J mice were each injected with 100K dyed OTIs retro-orbitally while under anesthesia. Recipient mice were associated with *S. epi* expressing the SIINFEKL antigen for two days before collecting tissues for flow cytometric analysis 8 days after the last association.

#### Immunofluorescence of mouse skin

Murine skin microscopy was performed as previously described (*10*, *11*). In brief, flank skin was shaved at the time of sample collection and fat was dissected using forceps. Skin was then fixed in 4% paraformaldehyde (Electron Microscopy Sciences) for one hour at 4°C. After fixing, samples were washed in 1X PBS 3 times for 5 minutes to remove excess paraformaldehyde. Samples were then submerged in 30% sucrose dissolved in water overnight at 4°C. Tissues were washed 3 times for 5 minutes in 1X PBS before freezing in Tissue-Tek® O.C.T. Compound (Electron Microscopy Sciences) and sectioned on a CryoStar NX70 (Fisher Scientific) into 14um sections. Tissue sections were thawed at room temperature protected from light before blocking with freshly-made blocking buffer (1% BSA, 1% fish gelatin, 2.5% donkey/goat serum, and 0.3%-1% Triton-X in 1X PBS) for 30 minutes at room temperature. Primary antibody staining was performed overnight at 4°C protected from light in a humidified chamber. When staining for surface markers, 03% Triton-X was used in the staining buffer. When staining for intracellular structures, 1% Triton-X was used. The next day, samples were washed with 1X PBS 3 times for 5 minutes each before staining with secondary antibody and DAPI. Finally, samples were washed with 1X PBS 3 times for 5 minutes each before allowing samples to fully dry and mounting with Fluoromount G (Thermo Fisher Scientific 00-4958-02).

#### Confocal microscopy and image processing

Images were captured on an Olympus Ixplore Spin microscope system with a 20x, 40x or a 60x objective or with a Leica Mica Microhub. Images were analyzed using FIJI. Maximum projection Z-stacks are shown. Colocalization and subcellular location was determined within single Z planes. All antibodies and their concentrations are listed in **Table S2.**

#### In vitro recall of *Staphylococcus*-specific effector T cells

To determine which dendritic cell population carried the *Staph* $CD8^{+}$ T cell antigens, we performed in vitro recall of *Staph*-specific polyclonal T cells by co-culturing them with sorted $tdTomato^{+}$ or $tdTomato^{-}$ DCs from K14-tdTomato mice.

K14-tdTomato mice were topically associated with *S. epi* on ears and flank skin for 3 days. Skin-draining lymph nodes were collected 3 days after the last association and mechanically digested by smashing between microscope slides before washing into 1ml of digest media (250 μg/mL Liberase, 1 mg/mL DNase in RPMI supplemented with 10% FBS) (*12*, *13*). Lymph nodes were enzymatically digested for 15 minutes at 37°C before further disrupting via pipetting. Lymph nodes were then enzymatically digested for another 15 minutes at 37°C before staining with antibodies.

Cells were sorted using a MA900 sorter (Sony). Cells were sorted directly into RPMI supplemented with 10% FBS. Antigen presenting cells were isolated by cell sorting ($CD19^{-}CD3^{-}NK1.1^{-}MHCII^{+}$).

*S. epi*-specific $CD45.1^{+}$ Teffs were generated by intradermally injecting $10^{7}$ CFUs in 10ul of 1X PBS into each ear of $CD45.1^{+}$ mice. 5 days after injection, skin-draining lymph nodes and spleens were collected and Teffs were enriched using anti-CD62L biotinylated antibody (Biolegend 104403) with anti-biotin microbeads (Miltenyi 130-090-485).

$CD45.1^{+}$ Teff cells were then co-cultured with sorted $tdTomato^{+}$ or $tdTomato^{-}$ APCs in RPMI supplemented with 10% FBS in a 96-well plate for up to 5 days at 37°C in a 5% CO2 atmosphere. After surface staining, Precision Count Beads (BioLegend 424902) were added to each sample to look for proliferation.

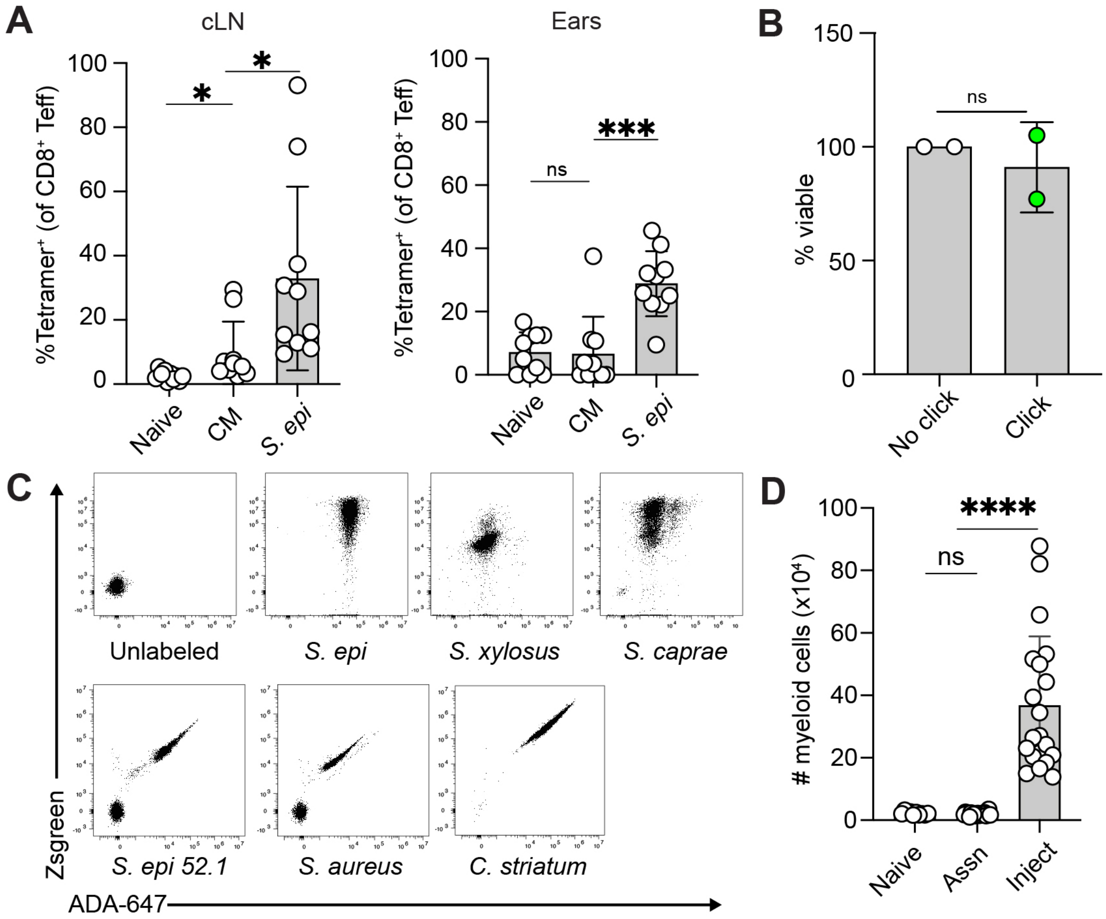


**Figure S1. Supporting data for Figure 1.** **(A)** Topical application of *S. epi* conditioned media is not sufficient to elicit an antigen-specific $CD8^+$ T cell response. **(B)** Using copper-independent click chemistry to metabolically label the Staph cell wall with DBCO dyes does not significantly impact bacteria viability. **(C)** Representative flow plots showing efficiency of our dual labeling strategy for various skin commensal species. **(D)** Myeloid ($CD45^+CD3^-CD19^-NK1.1^-$) cell invasion in skin of mice topically associated or intradermally injected with *Staph*. Bar graphs display means ± SD. * $P < 0.05$, ** $P < 0.01$, *** $P < 0.001$, **** $P < 0.0001$, ns = not significant (unpaired *t* test with Welch’s correction was used for two groups or one-way ANOVA followed by Turkey’s HSD post-hoc test correcting for all pairwise comparisons).

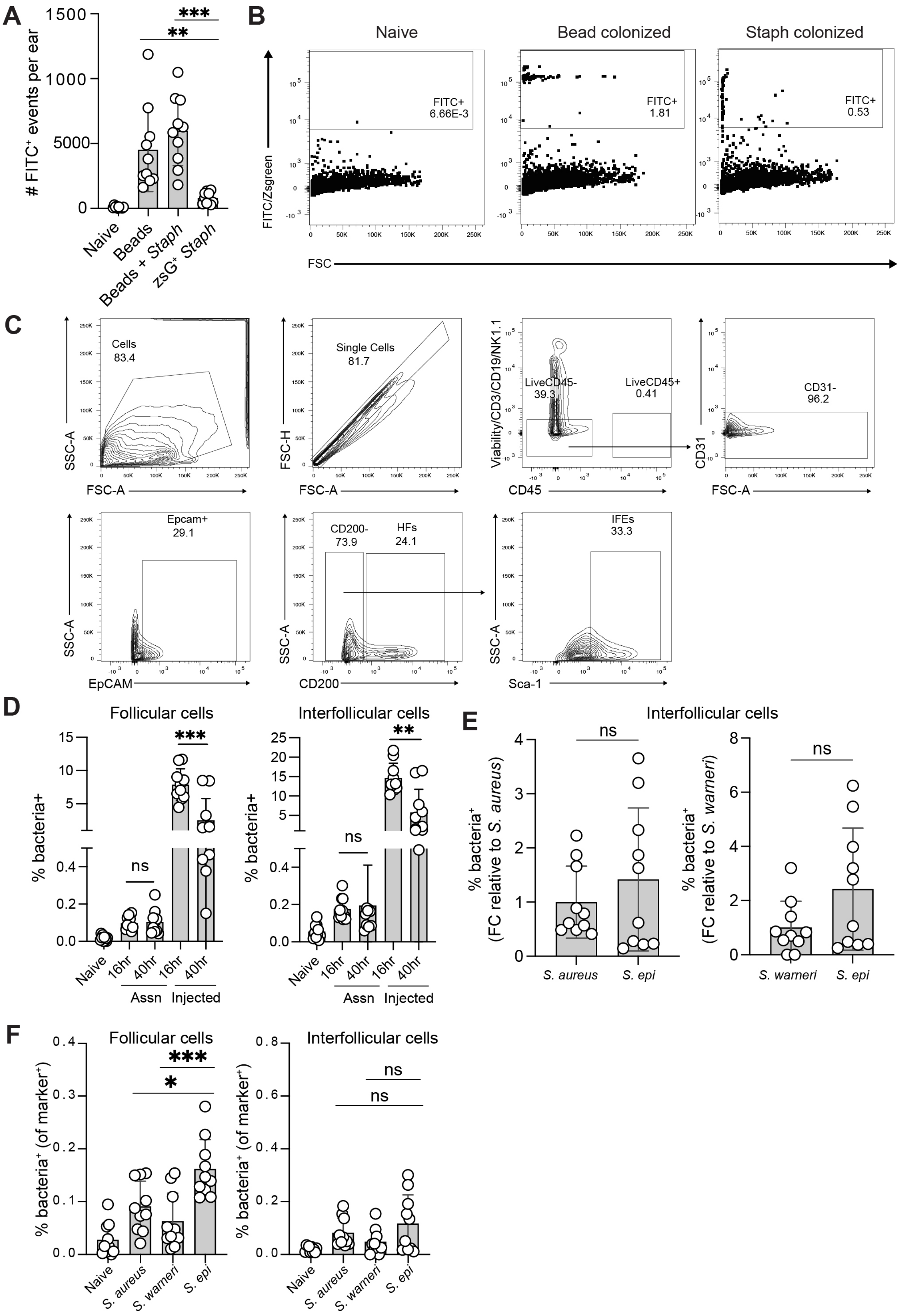

A
### FITC⁺ events per ear
1500
1000
5000
0
***
**
Naive
Beads
Beads + Staph
zsG⁺ Staph
B
Naive
Bead colonized
Staph colonized
FITC/Zsgreen
FSC
FITC+ 6.66E-3
FITC+ 1.81
FITC+ 0.53
$10^5$ $10^4$ $10^3$ 0 $-10^3$
0 50K 100K 150K 200K 250K
C
Cells 83.4
SSC-A
FSC-A
Single Cells 81.7
FSC-H
FSC-A
LiveCD45- 39.3
LiveCD45+ 0.41
Viability/CD3/CD19/NK1.1
CD45
CD31- 96.2
CD31
FSC-A
Epcam+ 29.1
SSC-A
EpCAM
CD200- 73.9
HFs 24.1
SSC-A
CD200
IFEs 33.3
SSC-A
Sca-1
0 50K 100K 150K 200K 250K
$-10^3$ 0 $10^3$ $10^4$ $10^5$
D
Follicular cells
% bacteria+
15 10 5
0.4 0.2 0.0
ns
***
Naive
16hr 40hr Assn
16hr 40hr Injected
Interfollicular cells
% bacteria+
25 20 15 10 5
0.4 0.2 0.0
ns
**
Naive
16hr 40hr Assn
16hr 40hr Injected
E
Interfollicular cells
% bacteria$^+$ (FC relative to S. aureus)
4 3 2 1 0
ns
S. aureus
S. epi
% bacteria$^+$ (FC relative to S. warneri)
8 6 4 2 0
ns
S. warneri
S. epi
F
Follicular cells
% bacteria$^+$ (of marker$^+$)
0.4 0.3 0.2 0.1 0.0
***
*
Naive
S. aureus
S. warneri
S. epi
Interfollicular cells
% bacteria$^+$ (of marker$^+$)
0.8 0.6 0.4 0.2 0.0
ns
ns
Naive
S. aureus
S. warneri
S. epi

**Figure S2. Supporting data for Figure 2.** **(A)** Number of $FITC^+$ or $ZsGreen^+$ events detected on the ears of topically associated mice after 8 hours, as detected by flow cytometry. $FITC^+$ beads were applied to the skin every 2 hours. **(B)** Representative flow plot showing the presence or $FITC^+$ beads or $ZsGreen^+$ *Staph* in bead-beaten ears. **(C)** Gating strategy for interfollicular cells and follicular cells. **(D)** Frequency of $bacteria^+$ follicular and interfollicular cells either injected or associated with $ZsGreen^+$ *S. epi* over 16 or 40 hours. **(E)** Frequency of $bacteria^+$ interfollicular cells across various *Staph* species. Data are graphed as fold change relative to *S. aureus* (left) or *S. warneri* (right). **(F)** Frequency of $bacteria^+$ follicular and interfollicular cells in mice associated with $CD8^+$ T cell-stimulatory and nonstimulatory strains. Bar graphs display means ± SD. * $P < 0.05$, ** $P < 0.01$, *** $P < 0.001$, **** $P < 0.0001$, ns = not significant (unpaired *t* test with Welch’s correction was used for two groups or one-way ANOVA followed by Turkey’s HSD post-hoc test correcting for all pairwise comparisons).

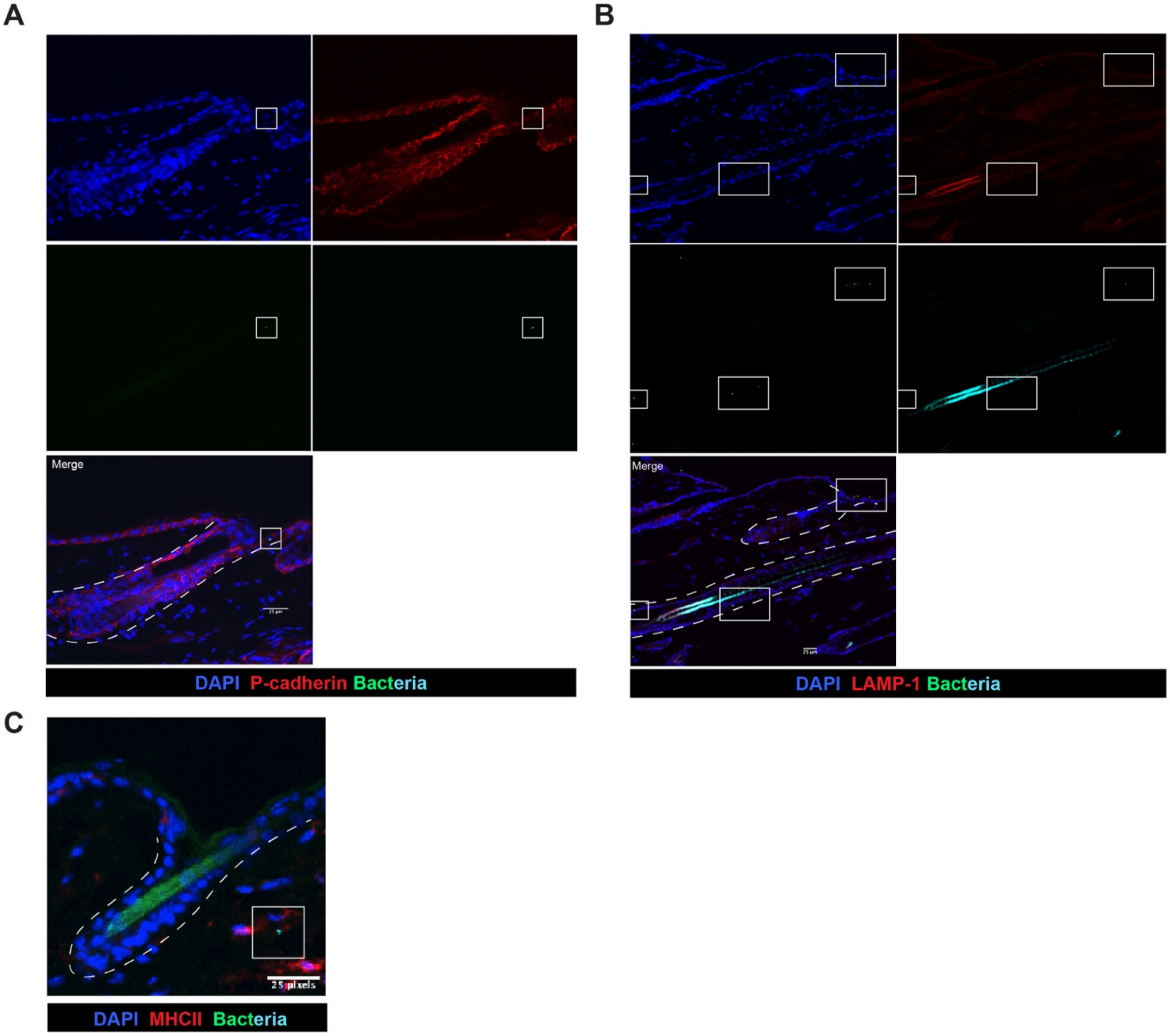


**Figure S3. Supporting data for Figure 3. (A)** Immunostaining of skin colonized with $ZsGreen^{+}AZDye647^{+}$ *S. epi*. Skin is stained with DAPI as well as a follicular marker, P-cadherin. **(B)** Immunostaining of skin colonized with $ZsGreen^{+}AZDye647^{+}$ *S. epi*. Skin is stained with DAPI as well as a late endosome/lysosomal marker, LAMP1. **(C)** Immunostaining of skin colonized with $ZsGreen^{+}AZDye647^{+}$ *S. epi*. Skin is stained with DAPI as well as MHCII, a marker for antigen-presenting cells. Hair follicles are outlined by white dashed lines.

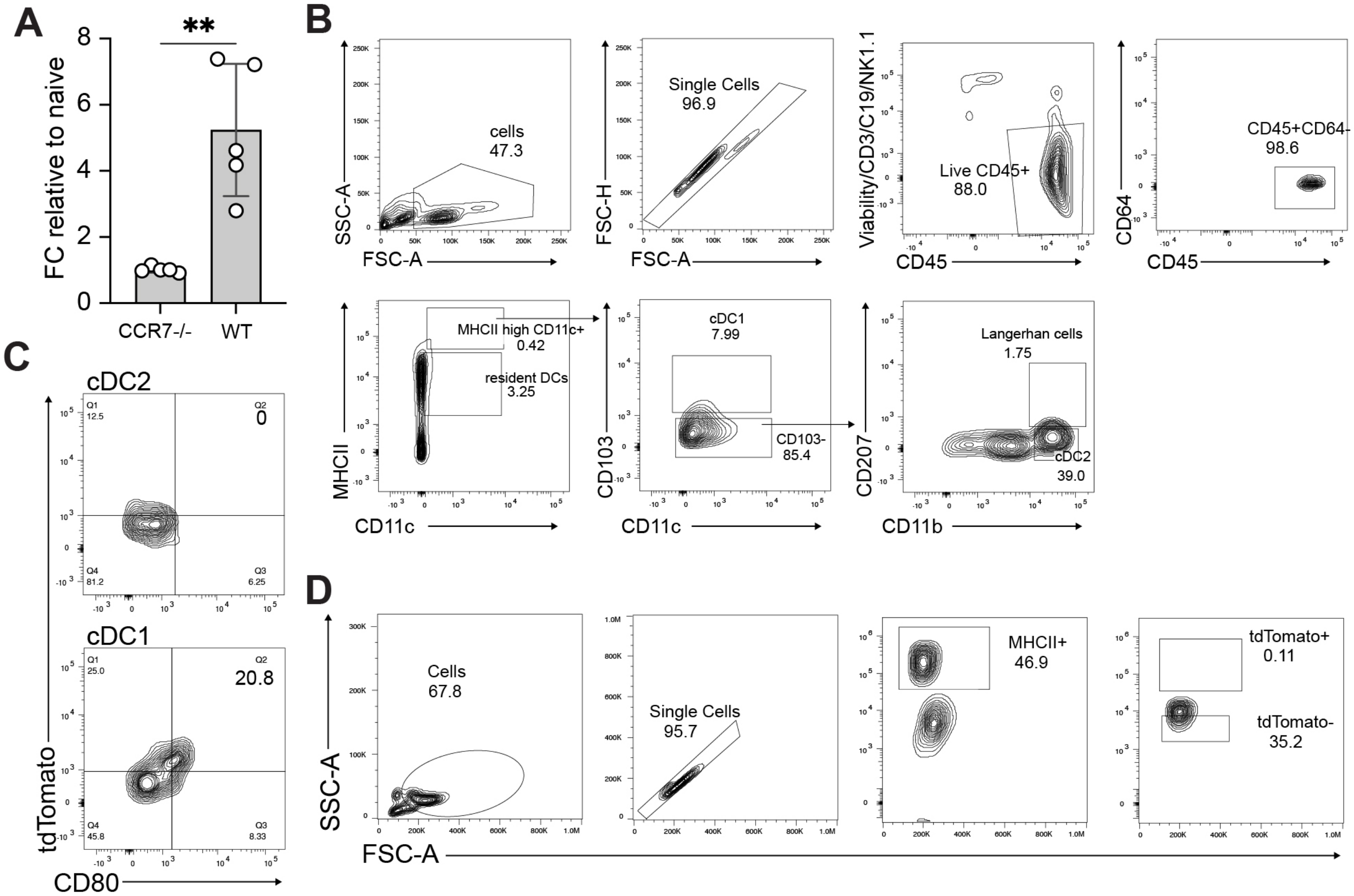


**Figure S4. Supporting data for Figure 4.**

**(A)** Topical application of *S. epi* expressing the SIINFEKL antigen does not induce OTI proliferation in the ear-draining lymph nodes of *Ccr7* -/- mice. **(B)** Representative flow plot showing gating of cDC1, cDC2, and resident DC populations in the lymph node. Gating strategy is based on the strategy as previously established (*20*). **(C)** Representative flow plots showing tdTomato and CD80 expression in cDC1 and cDC2 populations in the lymph nodes of K14-tdTomato mice. **(D)** Sorting strategy for isolating $tdTomato^{+}$ and $tdTomato^{-}$ DCs from lymph nodes of K14-tdTomato mice. Bar graphs display means ± SD. * $P < 0.05$, ** $P < 0.01$, *** $P < 0.001$, **** $P < 0.0001$, ns = not significant (unpaired *t* test with Welch’s correction was used for two groups or one-way ANOVA followed by Turkey’s HSD post-hoc test correcting for all pairwise comparisons).

### Table S1

| | **Table S1. Plasmids and Strains** | | | |
|---|---|---|---|---|
| **Species** | **Strain** | **Plasmid** | **Source** | **Other names** |
| *Staphylcococcus epidermidis* | NIHLM087 | NA | Gift of Julie Segre | |
| *Staphylococcus epidermidis* | LM087 Δ*agrCA* | NA | Gift of Will Owens | LM087Δ*agr* |
| *Staphylococcus epidermidis* | 52.1 | NA | Gift of Tami Lieberman | |
| *Staphylcoccus epidermidis* | $ZsGreen^{+}$ LM087 | pLI50-Ppen-ZsGreen | NIHLM087 transformed with pLI50 plasmid expressing ZsGreen | |
| *Staphylcoccus epidermidis* | LM087 wOTI | NA | Knockin in NIHLM087 using pIMAY_LM087-wOTI | LM087 wOTI |
| *Staphylococcus warneri* | ATCC27836 | NA | ATCC | |
| *Staphylococcus aureus* | RN4220 | NA | BEI | |
| *Corynebacterium striatum* | DSM20668 | NA | DSMZ | ATCC6940 |

| | **DNA Fragments** |
|---|---|
| **Fragment ID** | **Sequence** |
| zsG_gblock | gtcgactctagaggatccccgggtaccgagctcgaattcgttaactaattaatttaagaaggagatatacatatggctcagagtaaac<br>acggtttgacgaaagaaatgactatgaaatacagaatggaaggctgcgttgacggacacaagtttgtgattacgggcgaaggcatag<br>gatacccgtttaagggtaaacaggctatcaatttgtgtgtcgtcgaaggcggtccgttgccgttcgctgaggacatattaagtgctgcat<br>tcatgtatggaaacagagtttttacggaatatccacaggatatagttgactatttcaagaatagttgccctgcgggatatacatgggatc<br>gaagttttttatttgaagacggtgcagtatgtatatgtaacgctgacataactgtaagtgtggaagagaactgtatgtatcatgaatctaa<br>gttctatggtgtaaacttcccagcagacggtcctgttatgaaaaaaatgacggataattgggagccgagttgcgagaagataattcctg<br>ttccaaaacaaggcattttaaaaggcgacgtttcaatgtatttattattgaaagatggcggcagattacgatgtcagtttgacactgtcta<br>caaagcgaagtctgttccacgaaagatgccggactggcacttcattcagcataaattgactagagaagaccgaagtgacgcaaaa<br>aaccaaaagtggcacttgacagaacacgcgattgcgtcaggtagtgcgttgccatgaggcgcgcctattctaaatgcataataaata<br>ctgataacatc |

### Table S2

**Table S2. Antibodies and dyes used for flow cytometry and microscopy**

| Antigen | Species | Target species | Final concentration | Conjugate | Clone | Company | Catalog# |
|---|---|---|---|---|---|---|---|
| CD4 | Rat | Mouse | 1 µg / mL | BUV395 | RM4-5 | Invitrogen | 363-0042-82 |
| CD90.2 | Rat | Mouse | 1 µg / mL | BV421 | 54-2.1 | BioLegend | 140327 |
| CD90.2 | Rat | Mouse | 1 µg / mL | AF700 | 53-2.1 | BioLegend | 140323 |
| CD8β | Rat | Mouse | 1 µg / mL | BV605 | eBioH35-17.2 | BD Biosciences | 740387 |
| CD62L | Rat | Mouse | 1 µg / mL | FITC | MEL-14 | BioLegend | 104406 |
| TCRβ | Hamster | Mouse | 1 µg / mL | PerCP Cy5.5 | H57-597 | Invitrogen | 45-5961-82 |
| TCRβ | Hamster | Mouse | 1 µg / mL | BV711 | H57-597 | BioLegend | 109243 |
| TCRβ | Hamster | Mouse | 1 µg / mL | APC | H57-597 | BioLegend | 109212 |
| CD44 | Rat | Mouse | 1 µg / mL | PE | IM7 | BioLegend | 103007 |
| CD44 | Rat | Mouse | 1 µg / mL | PE-Cy7 | IM7 | BioLegend | 103027 |
| CCR6 | Hamster | Mouse | 1 µg / mL | APC | 29-2L17 | BioLegend | 129814 |
| CCR6 | Hamster | Mouse | 1 µg / mL | BV421 | 29-2L17 | BioLegend | 129818 |
| Sca-1 | Rat | Mouse | 1 µg / mL | BUV395 | D7 | BD Biosciences | 563990 |
| Ep-CAM | Rat | Mouse | 1 µg / mL | BV510 | G8.8 | BioLegend | 118231 |
| CD45 | Rat | Mouse | 1 µg / mL | BV711 | 30-F11 | BioLegend | 103147 |
| CD45 | Rat | Mouse | 1 µg / mL | PE-Cy7 | 30-F11 | BioLegend | 103113 |
| CD45 | Rat | Mouse | 1 µg / mL | FITC | 30-F11 | BioLegend | 103108 |
| CD31 | Rat | Mouse | 1 µg / mL | PerCP Cy5.5 | MEC13.3 | BioLegend | 102522 |
| CD200 | Rat | Mouse | 2 µg / mL | PE | OX-90 | BioLegend | 123807 |
| CD103 | Rat | Mouse | 1 µg / mL | BUV395 | M290 | BD Biosciences | 568715 |
| CD11b | Rat | Mouse | 1 µg / mL | BV421 | M1/70 | BioLegend | 101235 |
| CD64 | Mouse | Mouse | 1 µg / mL | BV605 | X54-5/7.1 | BioLegend | 139323 |
| CD64 | Mouse | Mouse | 1 µg / mL | PerCP Cy5.5 | X54-5/7.1 | BioLegend | 139307 |
| CD11c | Hamster | Mouse | 1 µg / mL | BV711 | N418 | BioLegend | 117349 |
| CD11c | Hamster | Mouse | 1 µg / mL | BUV395 | N418 | eBioscience | 363-0114-82 |
| CD80 | Hamster | Mouse | 1 µg / mL | FITC | 16-10A1 | BioLegend | 104705 |
| CD86 | Rat | Mouse | 1 µg / mL | PerCP Cy5.5 | GL-1 | BioLegend | 105027 |
| I-A/I-E | Rat | Mouse | 1 µg / mL | PE-Dazzle | M5/114.15.2 | BioLegend | 107647 |
| I-A/I-E | Rat | Mouse | 1 µg / mL | FITC | M5/114.15.2 | BioLegend | 107606 |
| I-A/I-E | Rat | Mouse | 1 µg / mL | BV605 | M5/114.15.2 | BioLegend | 107639 |
| CD207 | Mouse | Mouse | 1 µg / mL | APC | 4C7 | BioLegend | 144206 |
| CD3 | Rat | Mouse | 1 µg / mL | APC-Cy7 | 17A2 | BioLegend | 100221 |
| CD19 | Rat | Mouse | 1 µg / mL | APC-Cy7 | B4 | BioLegend | 115529 |
| NK1.1 | Rat | Mouse | 1 µg / mL | APC-Cy7 | PK136 | BioLegend | 108724 |
| CD45.1 | Mouse | Mouse | 1 µg / mL | BV711 | A20 | BioLegend | 110739 |
| CD45.2 | Mouse | Mouse | 1 µg / mL | FITC | 104 | BioLegend | 109806 |
| Ly6C | Rat | Mouse | 1 µg / mL | PE | HK1.4 | BioLegend | 128007 |
| Ly6G | Rat | Mouse | 1 µg / mL | APC | 1A8 | BioLegend | 127613 |
| Gamma globulin | Rat | NA | 1 µg / mL | NA | NA | Jackson | 012-000-002 |
| Viability dye | NA | NA | 1:500 | eFluor-780 | NA | eBiosciences | 553141 |
| DAPI | NA | NA | 1:10000 | NA | NA | Invitrogen | D3571 |
| P-cadherin | Goat | Mouse | 1 µg / mL | Unconjugated | Polyclonal | R&D Systems | AF761 |
| I-A/I-E | Rat | Mouse | 1 µg / mL | Unconjugated | M5/114.15.2 | BioLegend | 107601 |
| EEA1 | Mouse | Mouse | 1 µg / mL | AF594 | G-4 | Santa Cruz Biotechnology | sc-137130 AF594 |

| | | | | | | | |
|---|---|---|---|---|---|---|---|
| LAMP1 | Rat | Mouse | 1 µg / mL | Unconjugated | 1D4B | BioLegend | 121601 |
| IgG | Donkey | Goat | 3.75 µg / mL | Rhodamine (TRITC) | Polyclonal | Jackson ImmunoResearch | 705-025-003 |
| IgG | Donkey | Goat | 3.75 µg / mL | DyLight405 | Polyclonal | Jackson ImmunoResearch | 705-475-003 |
| IgG | Goat | Rat | 3.75 µg / mL | Rhodamine (TRITC) | Polyclonal | Jackson ImmunoResearch | 112-025-003 |
